# Return to Childhood Memories? Hippocampal-vmPFC Reorganization Accompanies the Loss of Autobiographical Memory Recency in Alzheimer’s Disease

**DOI:** 10.64898/2026.12.19.775480

**Authors:** Julia Taube, Malte Dommes, Christine Kindler, Pitshaporn Leelaarporn, Hannah Fischer, Chantal Reinecke, Hanna Huber, Annika Spottke, Rüdiger Stirnberg, Anja Schneider, Cornelia McCormick

**Affiliations:** University of Bonn, University Hospital Bonn, Clinic for Geriatric Psychiatry and Cognitive Disorders, Bonn, Germany; German Center for Neurodegenerative Diseases (DZNE), Bonn, Germany; Clinic for Neurology and Competence Center for Epilepsy, Beta Klinik Bonn GmbH, Bonn, Germany

**Author notes:** These authors contributed equally (Julia Taube, Malte Dommes, Christine Kindler).

## Abstract

**INTRODUCTION:** Autobiographical memory (AM) impairment is a hallmark of Alzheimer’s disease (AD); however, it remains unclear whether impairments are uniform across the lifespan or disproportionately affect memories from particular periods of life. We examined the behavioural and neural correlates of memory remoteness in the early AD spectrum.

**METHODS:** Twenty biomarker-confirmed patients on the AD spectrum (hereafter referred to as AD) and 25 healthy older adults completed two complementary AM paradigms: the Autobiographical Memory Sampling task and the Autobiographical Interview. Participants also underwent ultra-high-field 7T fMRI, structural MRI, and diffusion-weighted imaging. Functional analyses focused on the hippocampal and ventromedial prefrontal cortex (vmPFC) regions implicated in recent and remote AM retrieval.

**RESULTS:** Across both paradigms, AM in AD was both less accessible and reconstructed with less depth than in controls, with the greatest group difference in recent memories. Healthy older adults showed the expected recency gradient, producing increasingly rich episodic memories toward the present day, whereas this gradient was absent in AD. Reduced recollection was accompanied by broad reductions in internal details and phenomenological richness. Neurally, AD was associated with anterior hippocampal atrophy, reduced hippocampal recruitment, and loss of memory-age effects. In contrast, healthy older adults showed coordinated anterior-posterior gradients across the hippocampus-vmPFC network, with anterior regions preferentially engaged during recent memories and posterior regions during remote memories. In AD, this temporal organization was largely absent, and neural effects converged on the posterior vmPFC, a region selectively involved in remote-memory retrieval in healthy ageing.

**DISCUSSION:** Early AD is characterized by a loss of AM recency. Our findings suggest that degeneration of anterior hippocampal systems may disrupt the temporal organization of AM, shifting retrieval away from recent memories and toward remote memories supported by posterior vmPFC networks.

## Background

A striking observation frequently reported by patients, relatives, and clinicians is that individuals with early Alzheimer’s disease (AD) can often recount childhood memories in vivid detail while struggling to remember recent conversations, appointments, or everyday events. Although this apparent preservation of remote memories alongside the impairment of more recent experiences has become part of the clinical narrative surrounding AD, surprisingly little is known about how the temporal organization of autobiographical memory (AM) is affected.

In healthy ageing, AM remains largely preserved but becomes less episodically detailed, with reductions in event-specific information and increasing reliance on semantic or schematic knowledge (Levine et al., 2002; Aizpurua & Koutstaal, 2015). Meanwhile in AD, these changes are considerably more pronounced, with robust reductions in episodic details and vividness, as well as a preference to talk more about childhood memories (Rauchs et al. 2013, Simpson et al., 2023, Stramba Badiale et al. 2025). However, an important unresolved question is whether AM impairment in AD represents merely an amplification of normal ageing or whether the disease fundamentally alters the temporal architecture of AM itself (Irish 2023). While some studies have reported globally reduced autobiographical detail generation (Addis et al., 2009), others have suggested a temporal gradient characterised by relative preservation of childhood and early-adult memories compared to memories from the recent past (Kirk & Berntsen, 2018). Consequently, it remains unclear whether AD simply reduces episodic recollection overall or preferentially disrupts access to recent AM.

Current neurocognitive models provide a potential framework for understanding these effects. Recent AM is typically rich in contextual and perceptual detail and relies heavily on hippocampal processes supporting episodic reconstruction (Svoboda et al. 2006, Bonnici et al. 2012, Bonnici et al. 2018, Leelaarporn et al. 2024). In contrast, remote memories become increasingly schematic over time and are thought to depend more strongly on neocortical systems, particularly the ventromedial prefrontal cortex (vmPFC), which supports schema retrieval and integration of prior knowledge (Barry et al. 2019, McCormick et al. 2020, Taube et al. 2026). Evidence further suggests a temporal organization within the hippocampus, with the anterior portion showing greater involvement in recent AM and the posterior portion contributing more strongly to remote remembering (Bonnici et al., 2012; Bonnici et al. 2018). Given that AD pathology emerges early within medial temporal structures, especially anteriorly (Carlesimo et al. 2015), degeneration of hippocampal systems may disproportionately affect recent AM while increasing reliance on more schematic retrieval mechanisms supported by the vmPFC.

Despite the theoretical importance of this possibility, few studies have examined behavioural and neural indices of AM remoteness within the same cohort. To address this question, we combined two complementary measures of AM with ultra-high-field 7T fMRI. Behaviourally, we used the Autobiographical Memory Sampling (AMS, Robinson 1976, McNally et al., 1995) task to assess spontaneous access to AM and the Autobiographical Interview (AI, Levine et al. 2002) to quantify episodic detailedness and vividness across the lifespan. Neurally, we examined memory-age-dependent activity within the hippocampal and vmPFC systems during the retrieval of personally meaningful AMs. We hypothesised that AD would be associated with a graded loss of AM detailedness, reflected in a disruption of neural signatures within the hippocampus-vmPFC network.

## Methods and Materials

### Participants

Twenty-three participants on the Alzheimer’s disease (AD) spectrum were recruited from the Memory Clinic at the University Hospital Bonn. To ensure that participants were able to complete the extensive AM probing and MRI procedures, only individuals in the early clinical stages of the disease were included. The inclusion criteria comprised amnestic memory deficits and positive AD biomarker status according to the NIA-AA research framework (Jack Jr. et al., 2018). Following the exclusion of one participant with subjective cognitive decline and two participants with an MMSE score below the study threshold, the final sample comprised 20 biomarker-confirmed AD-spectrum patients (13 aMCI due to AD, 7 mild AD) and 25 controls matched for age and sex (Table 1). Sample sizes varied across neuroimaging modalities because additional imaging sequences were introduced during the course of the study and not all participants completed all imaging procedures. Exact sample sizes for each modality are reported in the Supplementary Materials (M2). The participants had normal or corrected-to-normal vision and no acute neurological or psychiatric comorbidities. Clinical characterisation of the AD group included CSF and/or amyloid-PET biomarker data, CERAD+ testing, and on some occasions, APOE genotyping and ATN classification. All participants underwent plasma pTau217 assessments. Because the groups differed in premorbid verbal intelligence, the WSTIQ was included as a covariate wherever possible. For additional clinical information on the AD group, see Supplementary Material (M1 and S1).

**Table 1.**
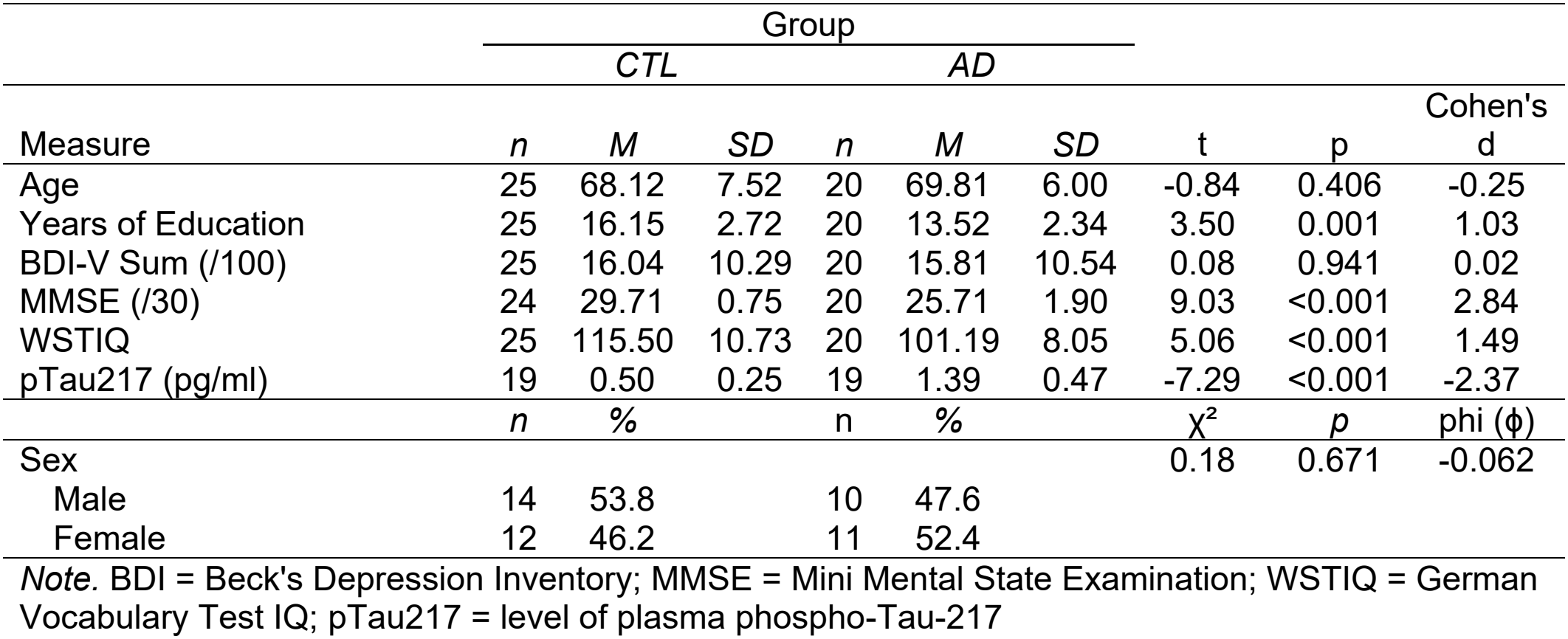
Demographics of the Study Sample.

|  | Group |  |  |  |  |  |  |  |  |
|  | *CTL* |  |  | *AD* |  |  |  |  |  |
| Measure | *n* | *M* | *SD* | *n* | *M* | *SD* | t | p | Cohen's d |
|---|---|---|---|---|---|---|---|---|---|
| Age | 25 | 68.12 | 7.52 | 20 | 69.81 | 6.00 | -0.84 | 0.406 | -0.25 |
| Years of Education | 25 | 16.15 | 2.72 | 20 | 13.52 | 2.34 | 3.50 | 0.001 | 1.03 |
| BDI-V Sum (/100) | 25 | 16.04 | 10.29 | 20 | 15.81 | 10.54 | 0.08 | 0.941 | 0.02 |
| MMSE (/30) | 24 | 29.71 | 0.75 | 20 | 25.71 | 1.90 | 9.03 | <0.001 | 2.84 |
| WSTIQ | 25 | 115.50 | 10.73 | 20 | 101.19 | 8.05 | 5.06 | <0.001 | 1.49 |
| pTau217 (pg/ml) | 19 | 0.50 | 0.25 | 19 | 1.39 | 0.47 | -7.29 | <0.001 | -2.37 |
|  | *n* | *%* |  | n | *%* |  | χ² | *p* | phi (ϕ) |
| Sex |  |  |  |  |  |  | 0.18 | 0.671 | -0.062 |
| Male | 14 | 53.8 |  | 10 | 47.6 |  |  |  |  |
| Female | 12 | 46.2 |  | 11 | 52.4 |  |  |  |  |

*Note.* BDI = Beck's Depression Inventory; MMSE = Mini Mental State Examination; WSTIQ = German Vocabulary Test IQ; pTau217 = level of plasma phospho-Tau-217

### Ethics Statement

All participants provided written informed consent. The study was approved by the Ethics Committee of the University Hospital Bonn (292/19) and preregistered on the Open Science Framework. Participants received financial compensation for participation.

### Neuropsychological assessment

Participants underwent a standardized neuropsychological assessment, including the Mini-Mental State Examination (MMSE; Folstein et al., 1975), German Vocabulary Test (WSTIQ; Schmidt et al., 1992) as an estimator for premorbid intelligence, and the Simplified Beck Depression Inventory (BDI-V; Beck et al. 1988, Schmitt et al., 2006). Patients additionally completed comprehensive memory clinic evaluation, including the Consortium to Establish a Registry for Alzheimer’s Disease (CERAD; Morris et al. 1989) battery.

### Study-related pTau217 blood levels

Plasma pTau217 concentrations were available for 38 participants (19 AD, 19 CTL) and were quantified using a Simoa ALZpath pTau217 assay (Quanterix). Beyond supporting the biological characterization of the AD group, plasma pTau217 measurements were included to assess whether controls showed evidence of preclinical AD pathology. As expected, pTau217 levels were significantly elevated in the AD group relative to CTL (AD: 1.39 ± 0.47 pg/ml; CTL: 0.50 ± 0.25 pg/ml; t(36) = −7.29, p < .001, d = −2.37). Applying the positivity threshold proposed by Ashton et al. (2024), only one participant in the AD group fell below the biomarker cut-off, whereas three control participants exceeded it. Excluding these individuals from subsequent analyses did not alter the overall pattern of results or statistical significance and were therefore retained in the final sample. Overall, the plasma biomarker findings supported the biological characterization of the AD cohort while indicating that the majority of control participants showed no evidence of AD-related pathology.

### Autobiographical memory assessment

AM was assessed using two complementary procedures targeting distinct aspects of remembering. The Autobiographical Memory Sampling task (AMS, Robinson 1976, McNally et al., 1995) measured the accessibility, specificity, and remoteness of AM by assessing rapid memory retrieval in response to cue words. The Autobiographical Interview (AI, Levine et al. 2002) examined the subsequent elaboration of AM by quantifying episodic richness and semantic content across the lifespan. Together, these measures allowed us to distinguish impairments in AM access from impairments in AM elaboration. To reduce potential confabulation, AM reported by participants in the AD group were independently verified with a relative or trusted informant.

### Autobiographical Memory Sampling (AMS)

Participants were presented with 20 emotional cue words (e.g., “brave”, “happy”) and asked to retrieve, as quickly as possible, a personally experienced AM associated with each cue word. They were instructed to retrieve a memory referring to a specific event occurring at a distinct time and place and lasting no longer than one day. Participants were given 60 seconds to retrieve the memory and briefly describe the event. Response latency was recorded using a stopwatch. Retrieved memories were then classified into one of five categories: specific memories (single events at a particular time and place, also called episodic memories), extended memories (events lasting longer than one day), categorical memories (repeated or habitual events), semantic associations (non-event-related personal knowledge), and omissions. For specific and extended memories, the age of the memory was additionally coded as recent (≤1 year) or remote (>1 year), allowing us to assess temporal retrieval biases. Inter-rater reliability was assessed in a subset of five participants (two controls and three AD patients). Agreement was substantial for memory classification (Cohen’s κ = .743) and excellent for response latency ratings (ICC(2,1) = .948, 95% CI [.635, .993], Shrout & Fleiss 1979).

### Statistical analysis of the AMS

Group differences in memory classifications and temporal gradients in AM accessibility were examined using mixed effects models with participant included as a random intercept. For the temporal-gradient analysis, specific and extended memories were combined into a single episodic memory measure and classified as either recent or remote. Response latencies were analyzed using one-way ANCOVAs. Bonferroni-corrected post hoc tests were used where appropriate.

### Autobiographical Interview (AI)

The AI (Levine et al., 2002) is a standardized measure of AM that quantifies episodic and semantic content of personal memories. Participants recalled one specific autobiographical event from each of five life periods: early childhood (up to age 11), adolescence (11–17 years), early adulthood (18–35 years), middle adulthood (36–55 years), and the previous 12 months. For each event, participants were instructed to describe the memory in as much detail as possible, followed by a standardized probing procedure. The narratives were audio-recorded, transcribed using noScribe (Dröge, 2023), and manually corrected. Following established AI scoring procedures, the narratives were segmented into individual details and classified as either internal or external. Internal details reflect episodic recollection of a specific event and include internal event, time, place, perceptual, and emotion/thought details. External details comprise semantic information, repetitions, metacognitive statements, and information that is not directly related to the target event. The internal and external subcategories were summed to yield total internal and external detail scores for each life period. Internal details are considered the primary measures of episodic AM. In addition, raters assigned qualitative ratings for time, place, perceptual as well as emotion/thought details, each on a 4-point scale (0–3). Episodic richness, the overall degree to which the participant conveyed a sense of re-experiencing the event, was rated on a 7-point scale (0–6). Ratings were summed into a composite score (maximum = 18).

To assess interrater reliability, 20% of the interviews were scored by a second rater. Inter-rater reliability was assessed using two-way random-effects, absolute agreement, single-rater intraclass correlations (ICC(A,1); McGraw & Wong, 1996), and interpreted according to Koo and Li (2016). Inter-rater reliability was good for internal details (ICC = .85, 95% CI [.70, .93]) and moderate for external details (ICC = .69, 95% CI [.51, .81]). Among the internal detail categories, reliability was good for perceptual (ICC = .89), emotion/thought (ICC = .82), and temporal details (ICC = .80), and moderate for place (ICC = .64) and event details (ICC = .59).

### Statistical analysis of the AI

Narrative detail counts were analyzed using linear mixed-effects models with participant included as a random intercept to account for repeated measurements. First, overall differences in detail counts were examined as a function of group and domain (internal vs. external). Second, internal and external details were analyzed separately across the five life periods using mixed-effects models fitted with restricted maximum likelihood estimation (REML). Planned Bonferroni-corrected post hoc comparisons were used to compare AD and control participants within each life period. Finally, to determine whether impairments in specific autobiographical detail categories varied across the lifespan, z-scores were calculated for each AD participant, life period, and subcategory relative to the corresponding control-group distribution. Repeated-measures ANOVAs and Bonferroni-corrected post hoc tests were then used to examine differences across subcategories and life periods.

### Multimodal MRI assessment

MRI was used to characterize the neural correlates of AM at the functional, structural, and microstructural levels. Functional MRI assessed brain activity during AM, voxel-based morphometry (VBM) quantified grey matter atrophy, and diffusion-weighted imaging (DWI) assessed white matter integrity. MRI data were acquired on a Magnetom 7T Plus ultra-high-field scanner (Siemens Healthineers) at the German Center for Neurodegenerative Diseases (DZNE), Bonn, Germany. Three participants did not undergo MRI scanning (two AD and one CTL), resulting in MRI data from 19 AD participants and 25 controls.

### Whole-brain fMRI

Whole-brain functional imaging was performed using a custom interleaved-multishot 3D EPI sequence optimized for submillimetre whole-brain fMRI at 7T (Stirnberg et al. 2016, 2017; TE = 21.6 ms, TRvol = 3.4 s, FA = 15°, matrix = 220 × 220 × 140, 0.9 mm isotropic resolution). The sequence combined Skipped-CAIPI 3.1 × 7z2 sampling using 3-shot segmentation (Stirnberg & Stöcker, 2021), volume-wise phase correction, variable echo-train lengths, and slab-selective binomial-121 water excitation to achieve high spatial resolution and whole-brain coverage. Participants completed two functional runs of approximately 15 minutes each. The first five volumes were discarded to ensure steady-state magnetisation, and field maps were acquired for distortion correction.

### Whole-brain T1-weighted structural imaging

High-resolution structural images were acquired using a custom multi-echo MP-RAGE sequence (0.6 mm isotropic resolution; TI = 1.1 s, TR = 2.5 s, TEs = 1.84/3.55/5.26/6.92 ms, FA = 7°, TA = 7:12 min) that was optimized for scanning efficiency and minimal geometric distortion (Brenner et al., 2013; van der Kouwe et al., 2008). The four echo images were combined using root mean square averaging.

### Diffusion-weighted images (DWI)

Whole-brain DWI were acquired using single-shot EPI (TR = 8.3 s, TE = 62 ms, 1.5 mm isotropic resolution, GRAPPA phase encode factor = 3, partial Fourier = 6/8, 82 slices, TA = 9:49 min). Diffusion encoding comprised 64 directions at b = 2000 s/mm² and two b0 volumes. One additional b0 volume was acquired with reversed phase encoding for susceptibility-induced distortion correction.

### fMRI autobiographical memory task

#### Stimuli selection

Approximately one week before scanning, participants selected 20 personally meaningful photographs depicting specific autobiographical events which spanned various periods of the individual’s life. Events had to be unique in time and place and personally experienced by the participant (corroborated by a relative for the AD group). For each photograph, the year and a brief event description were recorded. All participants were able to successfully recall the selected events during stimulus preparation. The temporal distribution of selected memories was comparable between groups, spanning much of the participants’ lifespan (approximately six decades).

#### fMRI AM task

During the scanning, participants viewed 15 randomly selected photographs (out of the 20) presented in a pseudorandom order and were instructed to vividly re-experience the depicted event (AM). After each retrieval period, the participants indicated whether they had successfully remembered the event. We used personal photographs rather than cue words to maximize retrieval success and ecological validity. In the control condition (PX), participants viewed a random number superimposed on a scrambled image and silently counted upwards before rating task difficulty. This control task was chosen to minimize AM demands while remaining feasible for patients with AD. The trial duration was fixed at 12 s, followed by a self-paced rating (maximum 5 s). Before scanning, the participants completed a brief practice session containing two AM and two control trials. During fMRI acquisition, two task runs were completed, resulting in 30 AM and 30 control trials. The experiment was implemented using Cogent2000 (UCL, London, UK).

#### Post-scan memory task

Following scanning, participants completed an unexpected recognition task comprising 15 photographs presented during scanning, five personal photographs not shown during scanning, and 10 matched unfamiliar photographs. For each image, participants indicated whether it had been seen during scanning, was their own but not presented during scanning, or did not belong to them. For the post-scan memory task, two summary measures were calculated. Error-corrected accuracy was defined as the percentage of correct responses minus the percentage of incorrect responses across all source categories. In addition, error-corrected recognition accuracy was calculated specifically for photographs that had been presented during scanning and reflected the percentage of correctly recognized scanner photographs minus the percentage of false-positive scanner responses.

#### fMRI preprocessing and analysis

MRI data were converted to NIfTI format and processed using SPM12 (Wellcome Centre for Human Neuroimaging, London, UK) implemented in MATLAB R2019b (MathWorks, Natick, MA, USA). Anatomical and functional images were manually reoriented along the AC-PC axis. Field-map-derived voxel displacement maps were used for distortion correction, after which functional images were realigned and unwarped. Structural images were averaged and co-registered with the functional data. Functional images were normalized to the study-specific DARTEL template generated for the VBM analysis, smoothed with a 6-mm FWHM Gaussian kernel, and high-pass filtered (128 s). At the first level, individual task models were estimated using Restricted Maximum Likelihood Estimation. Realignment parameters were included as nuisance regressors, together with task onsets. At the second level, AM was contrasted against PX. Within-group activation was assessed using one-sample t-contrasts (p < .001 unc., cluster extent > 50 voxels). Between-group differences were examined using two-sample t-contrasts with WSTIQ included as a covariate. In addition to whole-brain analyses (p < .001 unc., cluster extent > 50 voxels), hypothesis-driven small-volume correction analyses were conducted within bilateral hippocampal and ventromedial prefrontal cortex (vmPFC) masks (p < .01 unc., cluster extent > 20 voxels), generated from the Harvard-Oxford Atlas in FSL (see Figure S1).

### Parametric modulation

For each photograph presented during scanning, the age of the corresponding AM was determined from the year of the event. Memory age was entered as a continuous parametric modulator in the first-level fMRI model, allowing us to identify brain regions whose activity varied as a function of memory remoteness. Parametric modulation effects were assessed separately within the bilateral hippocampal and vmPFC masks and separately per group using one-sample t-contrasts with small-volume correction (p < .01 unc., cluster extent > 20 voxels).

### Voxel-based morphometry (VBM)

Structural analyses were performed using SPM12 (MATLAB R2019b). T1-weighted images were segmented into grey matter (GM), white matter (WM), and cerebrospinal fluid (CSF). DARTEL-imported images were generated and used to create a study-specific population template using Geodesic Shooting (Ashburner & Friston 2000, Ashburner, 2007). Grey matter images were normalized to this template, resampled to 1.5 mm isotropic resolution, and smoothed with a 6-mm FWHM Gaussian kernel. The total intracranial volume (TIV) was calculated for each participant. Quality control included visual inspection of segmentation, normalization, smoothing, and imaging artefacts. To identify regions of grey matter atrophy, whole-brain between-group comparisons were performed using independent two-sample t-tests. Analyses were conducted on DARTEL-normalized grey matter maps, with TIV and WSTIQ included as covariates. Statistical significance was assessed at p < .001 with a cluster extent threshold of >50 voxels.

### Diffusion MRI preprocessing and analysis

Diffusion MRI data were processed using FSL (v6.0.7.15, Smith et al. 2004, 2006). One control participant was excluded prior to preprocessing because of mismatched forward and reverse phase-encoding acquisitions, resulting in diffusion data from 13 participants with AD and 14 controls. Susceptibility-induced distortions were corrected using TOPUP (Andersson et al. 2003), followed by eddy-current and motion correction using EDDY (Andersson et al. 2003, Andersson & Sotiropoulos 2016). Fractional anisotropy (FA) and mean diffusivity (MD) maps were derived using diffusion tensor fitting. White matter integrity was assessed using Tract-Based Spatial Statistics (TBSS). Individual FA maps were nonlinearly registered to the FMRIB58_FA template, projected onto a study-specific mean FA skeleton (threshold FA > 0.2), and analyzed voxelwise. MD images were processed using the corresponding non-FA TBSS pipeline. To examine white matter alterations associated with AD, voxelwise group comparisons were performed using permutation-based nonparametric testing (5,000 permutations) with threshold-free cluster enhancement (TFCE). Age, sex, and education were included as covariates. Statistical significance was defined as family-wise-error-corrected p < .05 (Smith & Nichols, 2009).

## Results

### Reduced access to recent AM in early AD

The AMS assessed spontaneous access to AM. Overall retrieval success was comparable between groups, as omission rates did not differ significantly (p = .104). However, the access to the kind of retrieved memories differed substantially (see Fig.1 and Table S2). A significant Group × Memory Category interaction emerged (F(2.32,92.66) = 7.77, p < .001, η²p = .163, Greenhouse-Geisser corrected). Post hoc tests revealed that patients with AD retrieved significantly fewer specific AMs (p < .001) and significantly more semantic associations (p < .001) than controls, whereas groups did not differ in their production of extended memories, categorical memories, or omissions (all p’s > .10).

**Figure 1.**
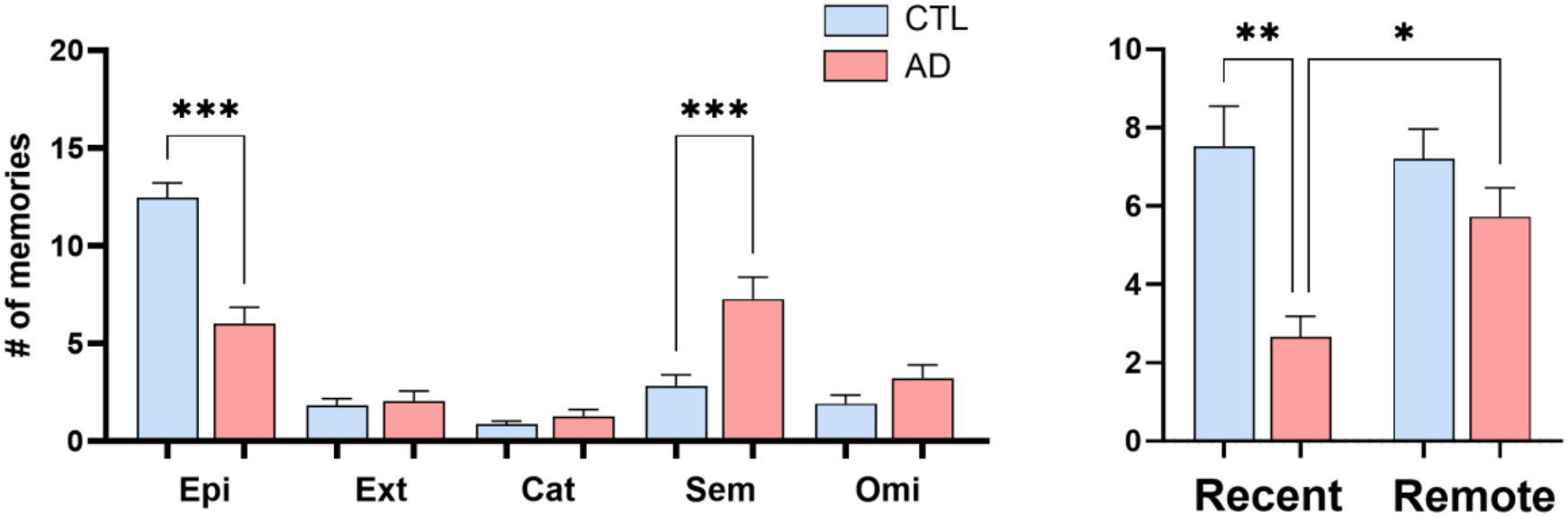
Access to AM. Left panel: Mean number of memories generated across all cue-word trials (n = 20), categorized as specific/episodic memories (Epi), extended events (Ext), categorical memories (Cat), semantic associations (Sem), or omissions (Omi). Right panel: Distribution of episodic and extended memories according to memory age (recent: ≤12 months; remote: >12 months). Error bars indicate SEM. AD, early-stage Alzheimer’s disease; CTL, controls. *p < .05, **p < .01, ***p < .001.

**Figure 2.**
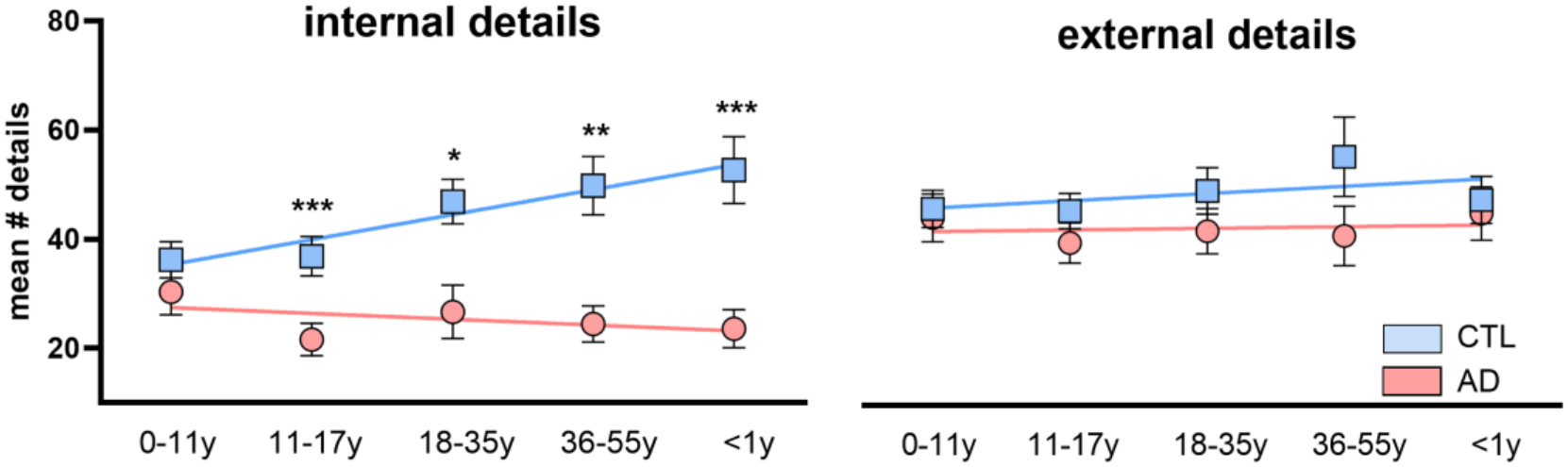
Loss of the AM recency gradient in AD. Mean (± SEM) internal (left) and external (right) detail counts across five autobiographical life periods in controls (CTL) and patients with early stage Alzheimer’s disease (AD). Controls showed a progressive increase in internal detail production toward more recent life periods, whereas this recency-related increase was absent in AD. Significant between-group differences were observed for all life periods, except childhood memories. *p < .05, **p < .01, ***p < .001.

To examine temporal gradients in episodic AM accessibility, specific and extended memories were combined into a single episodic memory measure and classified as either recent or remote. Comparisons among the resulting groups revealed a significant overall effect (F(2.032, 66.37) = 8.16, p = .0006, η²p = .677). Controls retrieved comparable numbers of recent and remote memories (p > .999), whereas patients with AD retrieved significantly fewer recent than remote memories (p = .020). Consistent with this pattern, the groups differed significantly in the number of recent memories retrieved (p = .001), but not in the number of remote memories (p = .466), indicating that the impairment was driven primarily by reduced access to memories from the recent past. Response latencies did not differ significantly between groups, either when considering all retrieved memories or specific memories only (both p > .13).

### Selective reduction of internal autobiographical details

For the AI, narrative length did not differ significantly between groups (CTL: M = 4361.12, SD = 2060.15; AD: M = 3412.05, SD = 1955.24; F(1,43) = 1.37, p = .25, η²p = .03). Similarly, the total number of details produced across narratives did not differ significantly between groups (CTL: M = 508.42, SD = 196.02; AD: M = 386.14, SD = 182.46; F(1,43) = 2.04, p = .16, η²p = .04). However, the composition of AM differed significantly between groups, as reflected by a significant reduction of internal details in AD (M = 388, SD = 187.00) compared to controls (M = 508.42, SD = 196.01; F(1,43) = 7.22, p = .01, η²p = .14), whereas external details were comparable (p = .64).

### Reduced AM recency gradient in patients with AD

To examine how episodic AM varied across the lifespan, internal detail counts were analyzed across the five life periods. Internal detail production varied significantly across autobiographical epochs (F(4.36, 96.93) = 9.97, p < .001). Importantly, the temporal profiles differed markedly between the groups. Controls showed a progressive increase in internal detail generation from childhood memories to memories from the previous year, whereas participants with AD did not show this recency-related increase. Consequently, group differences progressively increased toward more recent life periods. While internal detail counts did not differ significantly for childhood memories (p = .258), the controls produced significantly more internal details than the AD group for adolescence (p = .001), early adulthood (p = .013), middle adulthood (p = .005), and the previous year (p = .001).

In contrast, the production of external details remained stable throughout the lifespan. No significant effect of life period was observed for external details (F(3.14, 69.67) = 0.93, p = .435), and no significant group differences emerged for any life period (all p’s > .999).

Together, these findings indicate that controls show a robust AM recency gradient, characterised by increasingly rich episodic recollections for more recent events. This recency-related enhancement was largely absent in AD and was specific to internal episodic details, rather than external narrative content.

### Broad reductions in AM detail categories across the lifespan

To identify which components of episodic recollection contributed to the observed loss of AM recency, we examined individual detail subcategories across life periods. Across most subcategories and life periods, mean z-scores and their confidence intervals fell below the control group mean (z = 0), indicating a broad reduction in episodic detail generation in the AD group (see Fig.3). In particular, perceptual, temporal, emotion/thought, and internal event details were consistently reduced relative to controls across the lifespan.

**Figure 3.**
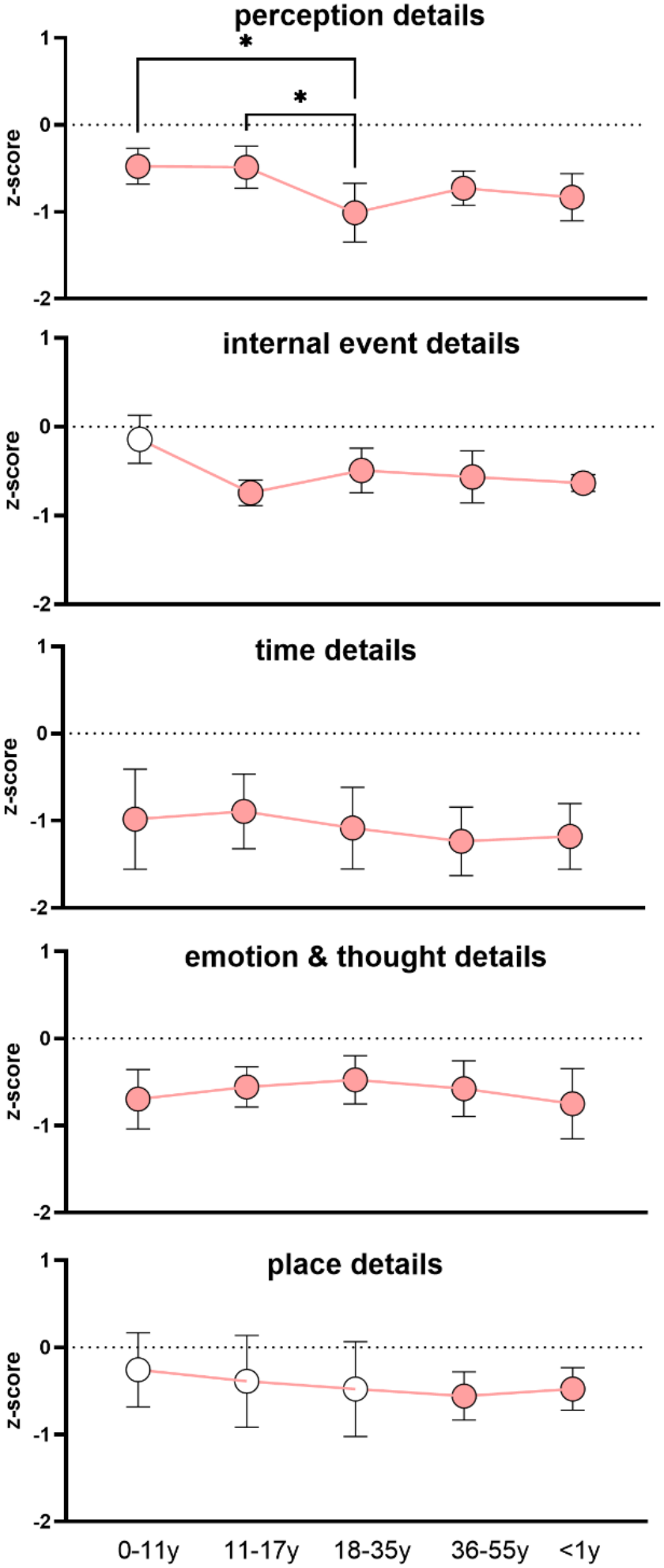
Lifespan profile of AM detail subcategories in AD. Mean z-scores (±95% CI) for AM detail subcategories across five life periods in the AD group, expressed relative to the control-group distribution (z = 0; dotted line). Negative z-scores indicate reduced detail generation relative to controls. Across most life periods, patients showed reductions in perceptual, internal event, temporal, emotion/thought, and place details. Perceptual details exhibited the strongest variation across life periods. Filled symbols denote subcategory scores whose 95% confidence intervals did not include zero, indicating performance below the control reference range; open symbols denote confidence intervals that crossed zero. *p < .05.

Among the internal detail categories, perceptual details showed the strongest modulation across life periods (F(4,80) = 5.718, p < .001, ηp² = .222). Bonferroni-corrected post-hoc comparisons revealed significantly greater reductions during early adulthood than in childhood and adolescence. Emotion/thought and temporal details were also consistently reduced across life periods, although they did not show significant variations between episodes. Internal event details appeared relatively preserved for childhood memories but were reduced in later life periods.

Conversely, external and semantic details were comparatively preserved and clustered closer to the control group mean. External event details varied significantly across life periods (F(4,80) = 2.626, p = .041, ηp² = .116), reflecting relatively higher scores for childhood and recent memories.

Together, these findings suggest that the loss of AM recency in early AD reflects a broad reduction in episodic recollection, with perceptual details showing the strongest modulation across the lifespan.

### Reduced phenomenological richness of AM

Qualitative ratings converged with the quantitative detail analyses. Across all dimensions, participants with AD received lower ratings than controls, including emotion/thought content, perceptual vividness, spatial and temporal information, as well as the broader measure of episodic richness and time integration. Independent-samples t-tests with Bonferroni correction confirmed significantly lower scores in the AD group across all ratings (all p’s < .05).

The largest group differences were observed for perceptual detail (CTL: M = 2.03, SD = 0.60; AD: M = 1.10, SD = 0.57) and episodic richness (CTL: M = 3.64, SD = 0.74; AD: M = 1.97, SD = 1.01). Together, these findings indicate that AM in early AD is characterized not only by reduced detail generation, but also by a broader loss of episodic richness and phenomenological quality.

In sum, the two AM tasks revealed a convergent temporal pattern. In the AMS, patients with AD preferentially retrieved remote AM and showed markedly reduced access to recent events. In the AI, the largest reductions in episodic detail were likewise observed for more recent memories, whereas group differences were smallest for childhood memories. Collectively, these findings indicate a shift toward remote memories during spontaneous retrieval and the loss of the normal AM recency gradient.

### Comparable AM performance during fMRI

During scanning, both groups reported successful retrieval for the vast majority of AM trials (CTL: 28.28 ± 6.03; AD: 27.00 ± 6.53 of 30 trials) and rated the control task as easy on most trials (CTL: 28.60 ± 5.97; AD: 28.05 ± 6.60 of 30 trials). ANCOVAs controlling for WSTIQ revealed no significant group differences in either AM retrieval success (p = .474) or control-task difficulty ratings (p = .653). Given the low frequency of unsuccessful memory retrieval and task difficulties in both groups, all trials were retained for subsequent fMRI analyses.

### Reduced post-scan memory performance in early AD

Participants with AD showed reduced post-scan memory performance compared to controls. Specifically, they demonstrated lower overall error-corrected accuracy across all photograph categories (81.5 ± 15.6% vs. 94.5 ± 3.6%; F(1,33) = 9.09, p < .005, η²p = .22), reduced recognition accuracy for autobiographical photographs that had been presented during scanning (85.5 ± 13.6% vs. 97.9 ± 7.7%; F(1,33) = 6.70, p = .015, η²p = .17), and higher omission rates (9.0 ± 9.8% vs. 0.9 ± 2.4%; F(1,33) = 6.69, p = .014, η²p = .17).

### Hippocampal loss and vmPFC reorganization shape AM retrieval in early AD

Controls showed the canonical AM network for AM retrieval (AM > PX), including robust engagement of the hippocampus, vmPFC, posterior cingulate cortex/precuneus, angular gyrus, and lateral temporal cortex (see Fig. 4). Participants with AD recruited a similar network, although activation appeared qualitatively reduced. Whole-brain comparisons revealed only subtle group differences, with a few voxels in the left parahippocampal gyrus and retrosplenial cortex for CTL > AD surviving our threshold. We therefore focused on our a priori regions of interest, the hippocampus and vmPFC, which have previously been implicated in the retrieval of recent and remote AM. Small-volume-corrected analyses revealed stronger bilateral hippocampal activation in controls than in the AD group (MNI right hippocampus: 24 −24 −7; left hippocampus: −27 −24 −10). In contrast, vmPFC recruitment showed a dissociative pattern, with controls preferentially engaging the anterior vmPFC (MNI vmPFC: −4 51 −5), whereas participants with AD exhibited greater activation in the posterior vmPFC (MNI vmPFC: 9 7-16).

**Figure 4.**
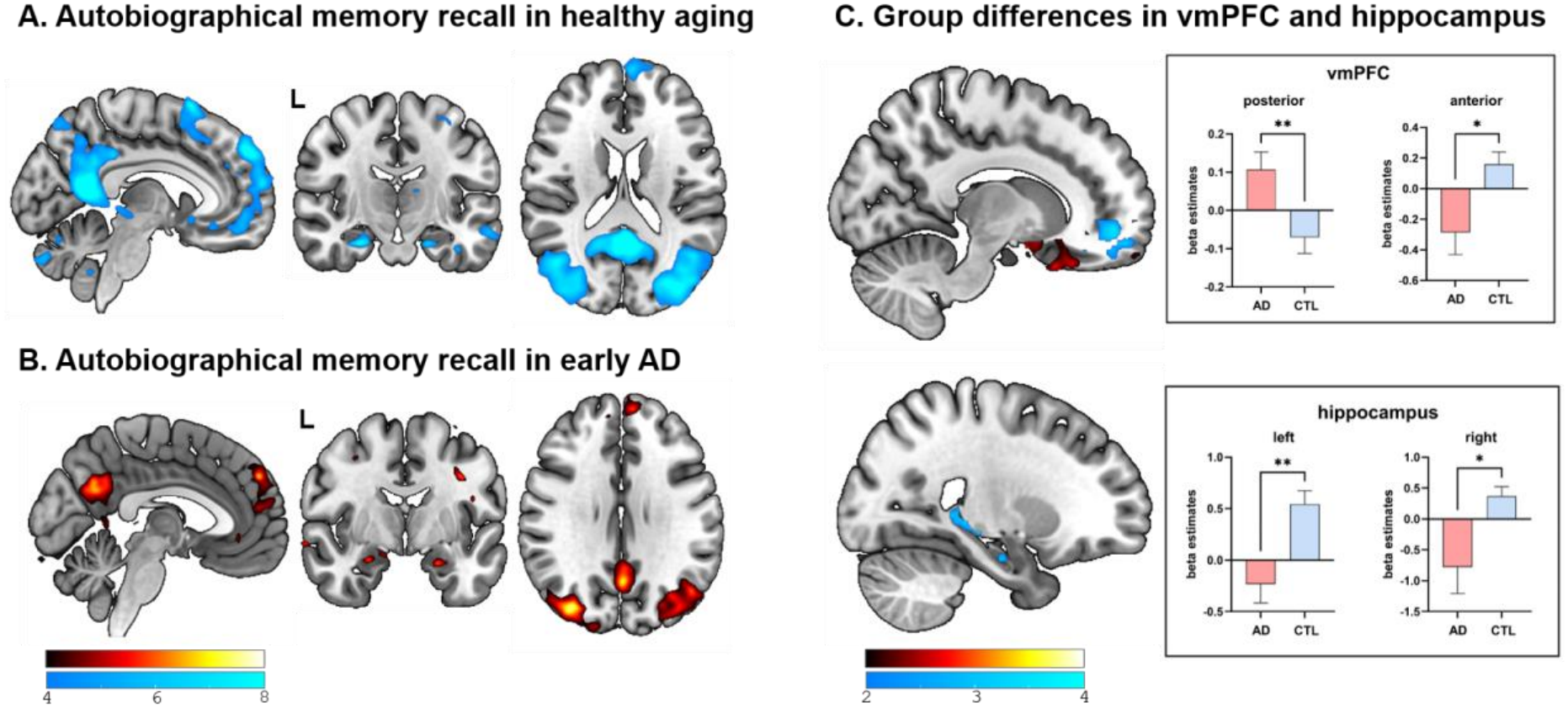
Altered hippocampal and vmPFC recruitment during AM in AD. (A) Whole-brain activation for AM > PX in the control group. (B) Corresponding activation patterns in participants with early AD. (C) Small-volume-corrected group comparisons revealed stronger bilateral hippocampal activation in controls and an anterior-posterior vmPFC dissociation, with greater anterior vmPFC recruitment in controls and greater posterior vmPFC recruitment in AD. Bar plots show the parameter estimates extracted from the peak voxels for illustration. Whole-brain analyses are displayed at p < .001, cluster size ≥ 50 voxels; ROI analyses at p < .01, small-volume corrected, cluster size ≥ 20 voxels.

### Remoteness of AM in healthy aging and AD

To determine whether neural responses varied as a function of AM age, we examined parametric modulation effects within the hippocampus and vmPFC (see Fig. 5). In controls, clear recency-remoteness gradients emerged across both regions. Anterior portions of the hippocampus (MNI right anterior hippocampus: 27 −6 −24; left anterior hippocampus: −22 −7 −22) and vmPFC (MNI anterior vmPFC: 3 49 −27) were preferentially engaged during retrieval of recent memories, whereas posterior portions of the hippocampus (MNI right posterior hippocampus: 34 −25 −13; left posterior hippocampus: −36 −31 −7) and vmPFC (MNI posterior vmPFC: 0 16 −19) showed greater responses to remote memories. Together, these findings indicate a coordinated temporal organization of AM across the hippocampus-vmPFC network. In AD, these temporal gradients were largely absent. No significant modulation by memory age was observed within the hippocampus. In contrast, vmPFC responses were biased toward remote memories across both anterior and posterior regions (MNI peak vmPFC: 7 24 −17). Thus, normal neural differentiation between recent and remote AM appeared substantially disrupted in early AD.

**Figure 5.**
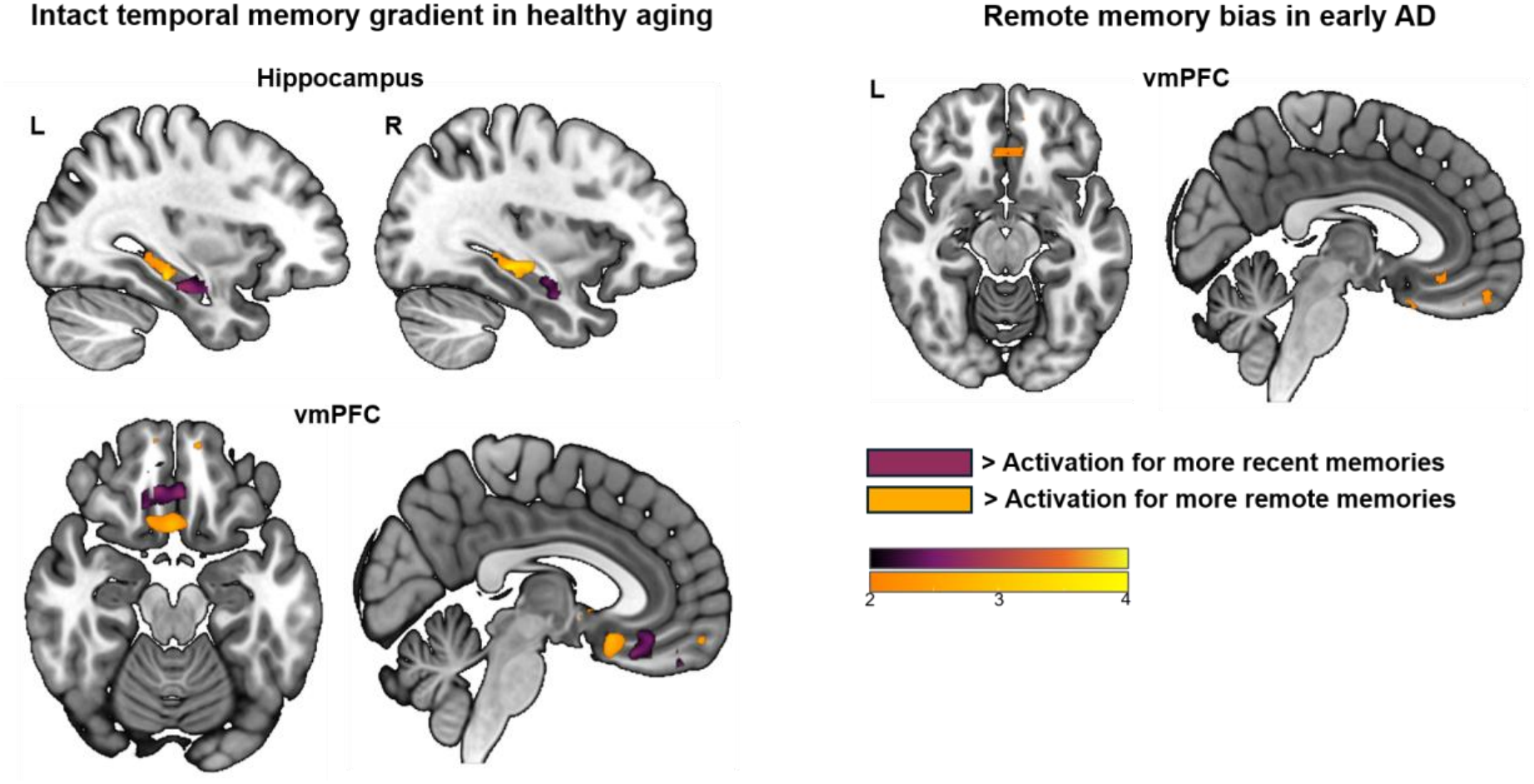
Remoteness of AM in healthy aging and AD. Controls exhibited coordinated anterior-posterior gradients within the hippocampus and vmPFC, with anterior regions preferentially responding to recent memories and posterior regions showing greater engagement during the retrieval of remote memories. In AD, this temporal organization was disrupted, characterized by absent hippocampal memory-age effects and a predominance of remote-memory-related responses within the vmPFC. Orange colors indicate greater activation for remote memories, whereas purple colors indicate greater activation for recent memories. ROI analyses at p < .01, small-volume corrected, cluster size ≥ 20 voxels.

### Selective anterior hippocampal atrophy in early AD

VBM revealed significantly reduced grey matter volume in the bilateral anterior hippocampi (MNI right anterior hippocampus: 30 −7 −22; left anterior hippocampus: −15 −6 −30) in the AD group (see Fig.6). No additional clusters survived the statistical threshold. Consistent with this focal pattern of atrophy, DWI revealed no significant group differences in white matter integrity. In total, these findings indicate that the AD cohort was characterised by relatively selective hippocampal involvement, consistent with an early stage of disease progression.

**Figure 6.**
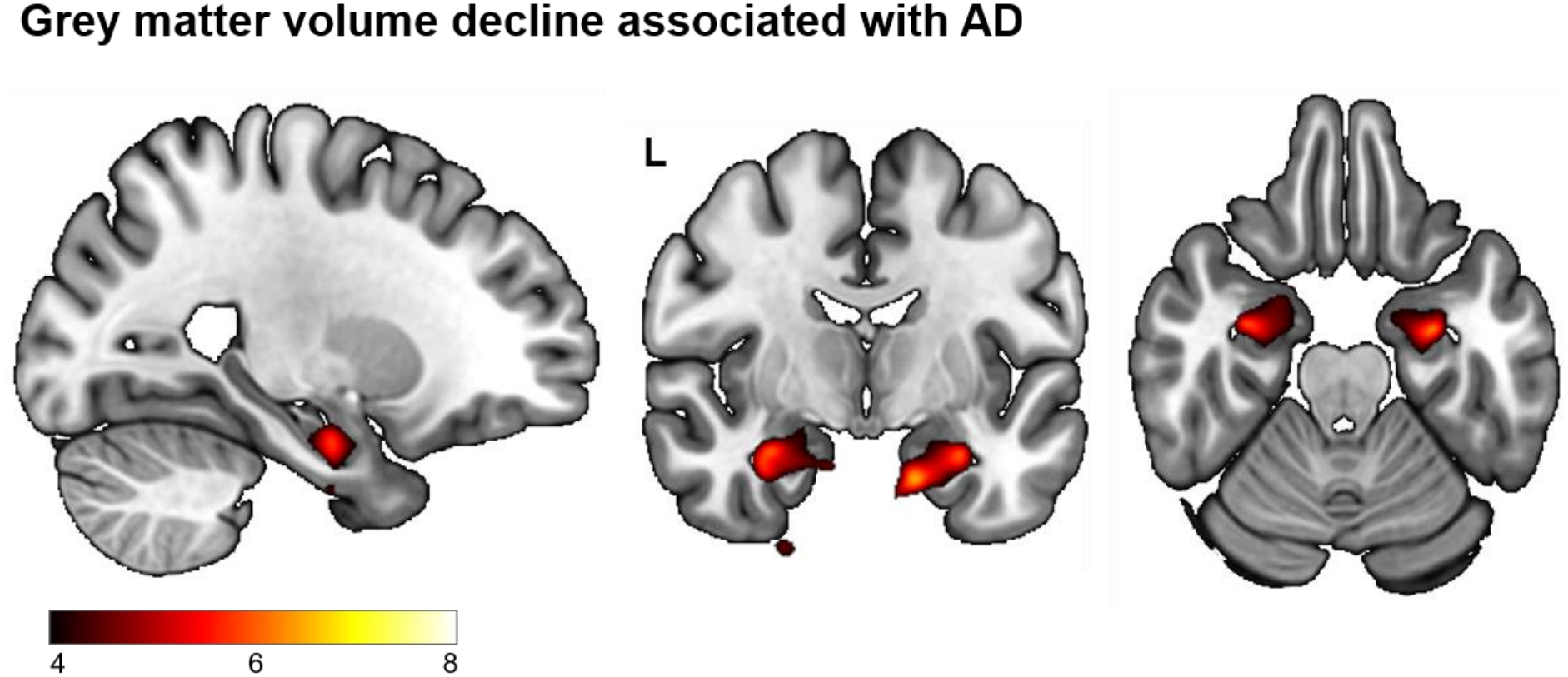
Focal hippocampal grey matter atrophy in AD. VBM revealed significantly reduced grey matter volume in participants with early-stage AD compared to controls. Structural differences were confined to the bilateral anterior hippocampi, with no additional clusters surviving the statistical threshold. These findings suggest relatively selective hippocampal involvement, consistent with an early stage of disease progression. Whole-brain analyses are displayed at p < .001 and cluster size ≥ 50 voxels.

## Discussion

Across two complementary AM paradigms, patients with early AD showed a disproportionate impairment of recent AM. Although AM was broadly compromised, impairments were most pronounced for recent events, and the typical recency-related increase in episodic richness was absent. Importantly, this behavioural alteration was accompanied by focal hippocampal abnormalities and altered vmPFC recruitment, suggesting that loss of AM recency reflects a broader reorganization of the neural systems supporting the temporal architecture of AM.

Previous work has shown that healthy aging is associated with reduced production of internal AM details and greater reliance on semantic or external information, although the magnitude of these effects is influenced by memory remoteness and retrieval methodology (Levine et al., 2002; Addis et al. 2008, Sheldon & Levine 2013, Aizpurua & Koutstaal, 2015, Acevedo-Molina et al. 2020). AM impairment in AD appears to follow a similar but more pronounced pattern, characterized by reduced episodic richness and relatively preserved non-episodic content (Addis et al., 2009; Simpson et al., 2023). However, surprisingly few studies have examined whether AM impairment varies systematically across the lifespan. While Addis et al. (2009) reported reduced internal detail generation across both recent and remote memories, Kirk and Berntsen (2018) found a clear temporal gradient, with better preservation of childhood and early-adult memories than recent AM. Extending these findings, we observed a spontaneous bias toward remote memories in the AMS and a loss of the normal AM recency gradient in the AI. Importantly, the AI further revealed that this effect was not driven by a selective impairment of individual episodic components, but by broad reductions across nearly all internal detail categories. Consequently, these findings suggest that early AD is characterised by a progressive loss of AM recency, reflecting both by the accessibility and episodic elaboration.

Current models suggest that recent and remote AM differ not only in age but also in how they are represented and reconstructed. Recent memories are typically rich in contextual and perceptual detail and therefore rely heavily on hippocampal processes supporting episodic reconstruction (Bonnici et al. 2012, Leelaarporn et al. 2024). In contrast, remote memories become progressively transformed over time and increasingly depend on neocortical knowledge structures, particularly within the vmPFC (Barry et al. 2019, McCormick et al. 2020), which has been linked to schema retrieval, integration of prior knowledge, and the representation of temporally extended experiences (Hebscher & Gilboa 2016, Taube et al. 2026).

Importantly, evidence further advocates for functional specialisation along the hippocampal long axis. The anterior hippocampus has been associated with the rapid construction of the core scene or gist of an event, whereas posterior hippocampal regions contribute more strongly to the recovery and integration of fine-grained perceptual and spatial details (Poppenk et al., 2013; Strange et al., 2014; Zeidman & Maguire, 2016). From this perspective, retrieving a recent AM may involve relatively effortless access to both a coherent event representation and its associated perceptual details. By contrast, the recall of remote memories may place greater demands on reconstructive processes because many event-specific details are no longer readily available and must be pieced together from distributed memory traces (Barry & Maguire, 2019; Bonnici & Maguire, 2018). Consistent with these accounts, healthy older adults in the present study exhibited clear memory-age gradients within the hippocampus. The anterior hippocampal regions showed greater recruitment during retrieval of recent memories, whereas the posterior regions were preferentially engaged during retrieval of remote AM. This pattern closely aligns with previous evidence suggesting that the hippocampal long axis supports different aspects of AM, ranging from the establishment of a coherent event representation to the recovery of perceptual and contextual details.

Opposed to healthy controls, this hippocampal temporal organisation was largely absent in AD. In line with previous work (Hirjak et al. 2017), patients showed reduced hippocampal recruitment, loss of memory-age modulation, and focal anterior hippocampal atrophy. These findings are notable given growing evidence that early AD pathology preferentially affects anterior hippocampal regions and that their integrity is closely linked to episodic memory performance (Ortega-Cruz et al., 2024; Fellgiebel & Yakushev 2011, Serrano-Pozo et al. 2021). One possibility is that degeneration of anterior hippocampal systems disproportionately disrupts recent AM. If anterior hippocampal mechanisms fail to support event construction properly, the otherwise typical advantage enjoyed by recent memories may be lost. As a result, recent and remote memories become increasingly similar, producing the behavioural shift toward remote AM observed in AD. This interpretation fits well with studies showing that not only AM but also related functions, such as scene construction and visual mental imagery that hinge on the anterior hippocampus, are impaired in AD (El Haj et al. 2015, 2016, 2017).

If degeneration of anterior hippocampal systems explains why recent memories are lost, altered vmPFC recruitment may help uncover why remote memories remain accessible. Previous work has demonstrated that remote AM are particularly well represented within the vmPFC and may become increasingly differentiated from recent memories over time (Bonnici et al., 2012, 2018; Barry et al., 2018; McCormick et al., 2020). The present findings extend this literature by demonstrating a clear anterior-posterior temporal gradient within the vmPFC itself. Much like the hippocampus, the anterior vmPFC was preferentially engaged by recent memories, whereas the posterior vmPFC showed greater responses to remote autobiographical events.

Previous evidence has suggested that AM in the presence of hippocampal pathology is accompanied by increased vmPFC recruitment. Meulenbroek et al. 2010 observed greater vmPFC engagement during AM retrieval in early AD, with vmPFC activity increasing as hippocampal volume decreased, which they interpreted as a compensatory response to hippocampal degeneration. A similar pattern was reported in temporal lobe epilepsy, where AM was associated with increased vmPFC recruitment in the context of hippocampal pathology (McCormick et al., 2018). Together, these findings suggest that enhanced vmPFC engagement may represent a common response to compromised hippocampal function.

Beyond replicating increased vmPFC recruitment, our findings point to a remarkably consistent involvement of the posterior vmPFC. Patients with AD showed greater activation in the posterior vmPFC during AM, closely matching the locus of the vmPFC effects reported by Meulenbroek et al. 2010 and McCormick et al. 2018. Moreover, in healthy older adults, this same posterior vmPFC region was preferentially engaged during retrieval of remote memories. In AD, the normal differentiation between recent and remote memories was lost, with both the anterior and posterior vmPFC showing a predominance of remote-memory-related responses. To conclude, these findings indicate that the posterior vmPFC may be a key locus of network reorganization provided that hippocampal contributions to AM become compromised, promoting a growing reliance on remote memories.

This interpretation is particularly intriguing in light of evidence linking the posterior vmPFC to the integration of temporally remote information. Hochman and colleagues (2010) showed that vmPFC lesions produce a pronounced recency bias, with individuals relying disproportionately on recent experiences while underutilizing more remote information, an effect that became progressively stronger as lesions extended into posterior vmPFC regions. In parallel, Hebscher and Gilboa (2016) proposed that the posterior vmPFC supports schema instantiation and the activation of contextually relevant prior knowledge. Given that remote AM becomes increasingly schematic over time, greater recruitment of the posterior vmPFC may therefore reflect increasing reliance on schema-based retrieval processes. Therefore strengthening the idea that the shift toward remote AM in AD may not simply reflect the preservation of older memories but rather a reorganization of AM toward posterior vmPFC-mediated schematic representations.

## Limitations

Several limitations should be acknowledged. First, the sample size was modest, particularly for the neuroimaging analyses, which may have limited sensitivity to detect more subtle effects. Second, AM retrieved during the structured interview and during fMRI were not identical events. Although both paradigms converged on a similar pattern of findings, behavioural and neural results should therefore not be interpreted as direct memory-by-memory correspondences. Finally, the cross-sectional design does not allow conclusions regarding the longitudinal evolution of AM impairments across the course of AD.

## Conclusions

Across behavioural and neuroimaging measures, early AD was characterised by a disproportionate loss of recent AM. AM impairments extended across the lifespan but were disproportionately greater for recent events, resulting in the loss of the normal recency gradient in episodic richness. Importantly, these behavioural alterations were accompanied by changes in the neural systems supporting AM. Healthy older adults showed a coordinated anterior-posterior organization across the hippocampus-vmPFC network, with anterior regions preferentially engaged during retrieval of recent memories and posterior regions showing greater involvement in remote memories. This temporal organization was largely absent in AD, coinciding with anterior hippocampal atrophy, reduced hippocampal recruitment, and a predominance of remote-memory-related responses within vmPFC. Ultimately these findings reinforce the postulate that AM impairment in AD reflects more than a general loss of episodic detail. Rather, degeneration of hippocampal systems may alter the balance of AM itself, reducing access to recent memories while increasing reliance on neural systems that support remote and increasingly schematic representations of the personal past.

## Acknowledgments

We are deeply grateful to all participants who generously contributed their time and effort to this study. We especially thank the patients with Alzheimer’s disease and their caregivers for their commitment and willingness to participate in the extensive assessments. We also thank the MRI team at the German Center for Neurodegenerative Diseases (DZNE), particularly Sascha Brunheim and Anke Rühling, for their invaluable support during MRI data acquisition. Finally, we sincerely thank the staff of the Memory Clinic at University Hospital Bonn for their valuable support in participant recruitment.

## References

Acevedo-Molina, M. C., Matijevic, S., & Grilli, M. D. (2020). Beyond episodic remembering: Elaborative retrieval of lifetime periods in young and older adults. Memory, 28(1), 83–93.

Addis, D. R., Sacchetti, D. C., Ally, B. A., Budson, A. E., & Schacter, D. L. (2009). Episodic simulation of future events is impaired in mild Alzheimer’s disease. Neuropsychologia, 47(12), 2660–2671.

Addis, D. R., Wong, A. T., & Schacter, D. L. (2008). Age-related changes in the episodic simulation of future events. Psychological Science, 19(1), 33–41.

Aizpurua, A., & Koutstaal, W. (2015). A matter of focus: Detailed memory in the intentional autobiographical recall of older and younger adults. Consciousness and Cognition, 33, 145–155.

Andersson, J. L., Skare, S., & Ashburner, J. (2003). How to correct susceptibility distortions in spin-echo echo-planar images: application to diffusion tensor imaging. NeuroImage, 20(2), 870–888.

Andersson, J. L., & Sotiropoulos, S. N. (2016). An integrated approach to correction for off-resonance effects and subject movement in diffusion MR imaging. NeuroImage, 125, 1063–1078.

Ashburner, J. (2007). A fast diffeomorphic image registration algorithm. NeuroImage, 38(1), 95–113.

Ashburner, J., & Friston, K. J. (2000). Voxel-based morphometry: The methods. NeuroImage, 11(6), 805–821.

Ashton, N. J., Brum, W. S., Di Molfetta, G., Benedet, A. L., Arslan, B., Jonaitis, E., … & Zetterberg, H. (2024). Diagnostic accuracy of a plasma phosphorylated tau 217 immunoassay for Alzheimer disease pathology. JAMA Neurology, 81(3), 255–263.

Barry, D. N., Chadwick, M. J., & Maguire, E. A. (2018). Nonmonotonic recruitment of ventromedial prefrontal cortex during remote memory recall. PLoS Biology, 16(7), e2005479.

Barry, D. N., & Maguire, E. A. (2019). Remote memory and the hippocampus: A constructive critique. Trends in Cognitive Sciences, 23(2), 128–142.

Beck, A. T., Steer, R. A., & Carbin, M. G. (1988). Psychometric properties of the Beck Depression Inventory: Twenty-five years of evaluation. Clinical Psychology Review, 8(1), 77–100.

Bonnici, H. M., Chadwick, M. J., Lutti, A., Hassabis, D., Weiskopf, N., & Maguire, E. A. (2012). Detecting representations of recent and remote autobiographical memories in vmPFC and hippocampus. Journal of Neuroscience, 32(47), 16982–16991.

Bonnici, H. M., & Maguire, E. A. (2018). Two years later: Revisiting autobiographical memory representations in vmPFC and hippocampus. Neuropsychologia, 110, 159–169.

Brenner, D., Stirnberg, R., Pracht, E. D., & Stöcker, T. (2013). ESMRMB 2013, 30th Annual Scientific Meeting, Toulouse, France, 3-5 October: Abstracts, Friday. Magnetic Resonance Materials in Physics, Biology and Medicine, 26, 151–301.

Carlesimo, G. A., Piras, F., Orfei, M. D., Iorio, M., Caltagirone, C., & Spalletta, G. (2015). Atrophy of presubiculum and subiculum is the earliest hippocampal anatomical marker of Alzheimer’s disease. Alzheimer’s & Dementia: Diagnosis, Assessment & Disease Monitoring, 1(1), 24–32.

Cohen, J. (1960). A coefficient of agreement for nominal scales. Educational and Psychological Measurement, 20(1), 37–46.

Dröge, K. (2023). noScribe: AI-powered Audio Transcription (Version 0.4.1).

El Haj, M., & Antoine, P. (2017). Discrepancy between subjective autobiographical reliving and objective recall: The past as seen by Alzheimer’s disease patients. Consciousness and Cognition, 49, 110–116.

El Haj, M., Antoine, P., Nandrino, J. L., & Kapogiannis, D. (2015). Autobiographical memory decline in Alzheimer’s disease: A theoretical and clinical overview. Ageing Research Reviews, 23, 183–192.

El Haj, M., Kapogiannis, D., & Antoine, P. (2016). Phenomenological reliving and visual imagery during autobiographical recall in Alzheimer’s disease. Journal of Alzheimer’s Disease, 52(2), 421–431.

Fellgiebel, A., & Yakushev, I. (2011). Diffusion tensor imaging of the hippocampus in MCI and early Alzheimer’s disease. Journal of Alzheimer’s Disease, 26(Suppl. 3), 257–262.

Folstein, M. F., Folstein, S. E., & McHugh, P. R. (1975). Mini-mental state. Journal of Psychiatric Research, 12(3), 189–198.

Hebscher, M., Barkan-Abramski, M., Goldsmith, M., Aharon-Peretz, J., & Gilboa, A. (2016). Memory, decision-making, and the ventromedial prefrontal cortex (vmPFC): the roles of subcallosal and posterior orbitofrontal cortices in monitoring and control processes. Cerebral Cortex, 26(12), 4590–4601.

Hirjak, D., Wolf, R. C., Remmele, B., Seidl, U., Thomann, A. K., Kubera, K. M., … & Thomann, P. A. (2017). Hippocampal formation alterations differently contribute to autobiographic memory deficits in mild cognitive impairment and Alzheimer’s disease. Hippocampus, 27(6), 702–715.

Hochman, G., Yechiam, E., & Bechara, A. (2010). Recency gets larger as lesions move from anterior to posterior locations within the ventromedial prefrontal cortex. Behavioural Brain Research, 213(1), 27–34.

Irish, M. (2023). Autobiographical memory in dementia syndromes—An integrative review. Wiley Interdisciplinary Reviews: Cognitive Science, 14(3), e1630.

Jack, C. R., Jr., Bennett, D. A., Blennow, K., Carrillo, M. C., Dunn, B., Haeberlein, S. B., … & Silverberg, N. (2018). NIA-AA research framework: Toward a biological definition of Alzheimer’s disease. Alzheimer’s & Dementia, 14(4), 535–562.

Kirk, M., & Berntsen, D. (2018). The life span distribution of autobiographical memory in Alzheimer’s disease. Neuropsychology, 32(8), 906–919.

Koo, T. K., & Li, M. Y. (2016). A guideline of selecting and reporting intraclass correlation coefficients for reliability research. Journal of Chiropractic Medicine, 15(2), 155–163.

Leelaarporn, P., Dalton, M. A., Stirnberg, R., Stöcker, T., Spottke, A., Schneider, A., & McCormick, C. (2024). Hippocampal subfields and their neocortical interactions during autobiographical memory. Imaging Neuroscience, 2, imag-2.

Levine, B., Svoboda, E., Hay, J. F., Winocur, G., & Moscovitch, M. (2002). Aging and autobiographical memory: Dissociating episodic from semantic retrieval. Psychology and Aging, 17(4), 677–689.

McGraw, K. O., & Wong, S. P. (1996). Forming inferences about some intraclass correlation coefficients. Psychological Methods, 1(1), 30–46.

McCormick, C., Barry, D. N., Jafarian, A., Barnes, G. R., & Maguire, E. A. (2020). vmPFC drives hippocampal processing during autobiographical memory recall regardless of remoteness. Cerebral Cortex, 30(11), 5972–5987.

McCormick, C., Moscovitch, M., Valiante, T. A., Cohn, M., & McAndrews, M. P. (2018). Different neural routes to autobiographical memory recall in healthy people and individuals with left medial temporal lobe epilepsy. Neuropsychologia, 110, 26–36.

McNally, R. J., Lasko, N. B., Macklin, M. L., & Pitman, R. K. (1995). Autobiographical memory disturbance in combat-related posttraumatic stress disorder. Behaviour Research and Therapy, 33(6), 619–630.

Morris, J. C., Heyman, A., Mohs, R. C., Hughes, J. P., van Belle, G., Fillenbaum, G. D., … & Clark, C. (1989). The Consortium to Establish a Registry for Alzheimer’s Disease (CERAD). Part I. Clinical and neuropsychological assessment of Alzheimer’s disease. Neurology, 39(9), 1159–1165.

Ortega-Cruz, D., Bress, K. S., Gazula, H., Rabano, A., Iglesias, J. E., & Strange, B. A. (2024). Three-dimensional histology reveals dissociable human hippocampal long-axis gradients of Alzheimer’s pathology. Alzheimer’s & Dementia, 20(4), 2606–2619.

Poppenk, J., Evensmoen, H. R., Moscovitch, M., & Nadel, L. (2013). Long-axis specialization of the human hippocampus. Trends in cognitive sciences, 17(5), 230–240.

Rauchs, G., Piolino, P., Bertran, F., de La Sayette, V., Viader, F., Eustache, F., & Desgranges, B. (2013). Retrieval of recent autobiographical memories is associated with slow-wave sleep in early AD. Frontiers in Behavioral Neuroscience, 7, 114.

Robinson, J. A. (1976). Sampling autobiographical memory. Cognitive Psychology, 8(4), 578–595.

Schmitt, M., Altstötter-Gleich, C., Hinz, A., Maes, J., & Brähler, E. (2006). Normwerte für das vereinfachte Beck-Depressions-Inventar (BDI-V) in der Allgemeinbevölkerung. Diagnostica, 52(2), 51–59.

Serrano-Pozo, A., Das, S., & Hyman, B. T. (2021). APOE and Alzheimer’s disease: Advances in genetics, pathophysiology, and therapeutic approaches. The Lancet Neurology, 20(1), 68–80.

Sheldon, S., & Levine, B. (2013). Same as it ever was: Vividness modulates the similarities and differences between the neural networks that support retrieving remote and recent autobiographical memories. NeuroImage, 83, 880–891.

Shrout, P. E., & Fleiss, J. L. (1979). Intraclass correlations: Uses in assessing rater reliability. Psychological Bulletin, 86(2), 420–428.

Simpson, S., Eskandaripour, M., & Levine, B. (2023). Effects of healthy and neuropathological aging on autobiographical memory: A meta-analysis of studies using the autobiographical interview. The Journals of Gerontology: Series B, 78(10), 1617–1624.

Smith, S. M., Jenkinson, M., Johansen-Berg, H., Rueckert, D., Nichols, T. E., Mackay, C. E., … & Behrens, T. E. (2006). Tract-based spatial statistics: Voxelwise analysis of multi-subject diffusion data. NeuroImage, 31(4), 1487–1505.

Smith, S. M., Jenkinson, M., Woolrich, M. W., Beckmann, C. F., Behrens, T. E., Johansen-Berg, H., … & Matthews, P. M. (2004). Advances in functional and structural MR image analysis and implementation as FSL. NeuroImage, 23, S208–S219.

Smith, S. M., & Nichols, T. E. (2009). Threshold-free cluster enhancement: Addressing problems of smoothing, threshold dependence and localisation in cluster inference. NeuroImage, 44(1), 83–98.

Stirnberg, R., Brenner, D., Stöcker, T., & Shah, N. J. (2016). Rapid fat suppression for three-dimensional echo planar imaging with minimized specific absorption rate. Magnetic Resonance in Medicine, 76(5), 1517–1523.

Stirnberg, R., Huijbers, W., Brenner, D., Poser, B. A., Breteler, M., & Stöcker, T. (2017). Rapid whole-brain resting-state fMRI at 3T: Efficiency-optimized three-dimensional EPI versus repetition time-matched simultaneous-multislice EPI. NeuroImage, 163, 81–92.

Stirnberg, R., & Stöcker, T. (2021). Segmented k-space blipped-controlled aliasing in parallel imaging for high spatiotemporal resolution EPI. Magnetic Resonance in Medicine, 85(3), 1540–1551.

Stramba-Badiale, C., Frisone, F., Biondi, D., & Riva, G. (2025). Autobiographical memory in Alzheimer’s disease: a systematic review. Frontiers in Neurology, 16, 1546984.

Strange, B. A., Witter, M. P., Lein, E. S., & Moser, E. I. (2014). Functional organization of the hippocampal longitudinal axis. Nature reviews neuroscience, 15(10), 655–669.

Svoboda, E., McKinnon, M. C., & Levine, B. (2006). The functional neuroanatomy of autobiographical memory: A meta-analysis. Neuropsychologia, 44(12), 2189–2208.

Taube, J., Leelaarporn, P., Bilzer, M., Stirnberg, R., Sagik, Y., & McCormick, C. (2026). From single scenes to extended scenarios: The role of the ventromedial prefrontal cortex in the construction of imagery-rich events. PLoS ONE, 21(2), e0324764.

van der Kouwe, A. J., Benner, T., Salat, D. H., & Fischl, B. (2008). Brain morphometry with multiecho MPRAGE. NeuroImage, 40(2), 559–569.

Winkler, A. M., Ridgway, G. R., Webster, M. A., Smith, S. M., & Nichols, T. E. (2014). Permutation inference for the general linear model. NeuroImage, 92, 381–397.

Zeidman, P., & Maguire, E. A. (2016). Anterior hippocampus: the anatomy of perception, imagination and episodic memory. Nature Reviews Neuroscience, 17(3), 173–182.

