## Supplementary Materials for "Return to Childhood Memories? Hippocampal-vmPFC Reorganization Accompanies the Loss of Autobiographical Memory Recency in Alzheimer’s Disease"

**Affiliation and notes**

[1] University of Bonn, University Hospital Bonn, Clinic for Geriatric Psychiatry and Cognitive Disorders, Bonn, Germany

[2] German Center for Neurodegenerative Diseases (DZNE), Bonn, Germany

[3] Clinic for Neurology and Competence Center for Epilepsy, Beta Klinik Bonn GmbH, Bonn, Germany

* These authors contributed equally

**Corresponding author:** cornelia.mccormick@ukbonn.de

**M1. Additional clinical data for the AD group**. Mean disease duration for the AD group was 1.95 y (± 2.13 y).

Four of the patients presented with a positive Amyloid-PET and 19 patients were diagnosed via neurodegenerative biomarkers in cerebrospinal fluid. Specifically, Amyloid beta-40 = 11031.46 pg/ml (± 3741.09 pg/ml), Amyloid beta-42 = 969.96 pg/ml (± 987.95 pg/ml), pathological in n=7 (36.8%), Amyloid beta-42/beta-40 quotient = 0.106 (± 0,153), pathological in n=15 (78.9%), pTau of 173.07 pg/ml (± 209.80 pg/ml), pathological in n=18 (94.7%), Amyloid beta-42/pTau quotient of 6.75 (± 3.14), pathological in n=5 (out of 8 only, 62.5%), total Tau of 782.47 pg/ml (± 338.64 pg/ml) pathological in n= 17 (89.5%). ATN-Status (Jack Jr. et al. 2018) were noted as n=19 A+T+N+, n=1 A+T+N-.

Previous cranial MRI diagnostic was available for 19 patients: 8 patients presented with hippocampal and/or temporomesial atrophy, 1 patient with biparietal atrophy, 3 patients with global/diffuse atrophy, 3 patients with white matter lesions and microangiopathy, 1 patient with an old small cerebellar infarct and 5 patients presented with no pathological findings. These MRI reports were taken from patient data history.

The Consortium to Establish a Registry for Alzheimer's Disease (CERAD, Morris et al. 1989) test battery was conducted as part of their clinical assessment, except for one patient.

APOE allele status was assessed for 12 patients with molecular-genetic testing: 4 patients were homozygous for the APOE allele (APOE ε4/ ε4), 8 participants were heterozygous for the APOE allele (APOE ε3/ ε4).

10 AD participants received anti-dementia medication (n=4 Donepezil, n=5 Rivastigmin, n=1 Galantamin) and 6 AD participants received antidepressants at point of testing. No other relevant anti-dementive or anti-depressive medication was recorded.

### **M2. Sample availability across analyses**.

Sample sizes varied across analyses because not all participants completed every procedure and because additional assessments were introduced during the course of the project. The AMS was available for 25 controls and 18 participants with AD. The AI was available for 25 controls and 20 participants with AD. MRI and fMRI analyses included 25 controls and 19 patients with AD. Diffusion MRI was available for a subset of participants (14 controls, 13 patients with AD). Plasma pTau217 measurements were available for 19 controls and 19 patients with AD. Post-scan recognition analyses were based on 19 controls and 17 patients with AD.

| Measure | *M* | *SD* | *Min* | *Max* |
|---|---|---|---|---|
| Age at Diagnosis (years) | 67.86 | 7.02 | 53 | 81 |
| Duration of Diseases (years) | 1.95 | 2.13 | 0 | 8 |
| CSF Biomarker (pg/ml) | | | | |
| Aβ40 | 11031.46 | 3741.10 | 3261 | 18143 |
| Aβ42 | 969.96 | 987.95 | 345.20 | 4905.00 |
| Aβ42/Aβ40 | 0.11 | 0.15 | 0.03 | 0.73 |
| p-Tau | 173.07 | 209.80 | 48.46 | 986.00 |
| Aβ42/p-Tau | 6.74 | 3.14 | 2.38 | 13.80 |
| total Tau | 782.47 | 338.64 | 187.73 | 1358.90 |
| CERAD (z-scores) | | | | |
| Semantic Fluency | -0.93 | 1.20 | -3.8 | 1.2 |
| Boston Naming Test | 0.24 | 0.96 | -1.7 | 1.3 |
| Word List - Learning Total | -1.68 | 1.17 | -3.9 | 0.5 |
| Word List - Learning Trial 1 | -1.42 | 1.14 | -3.8 | 0.5 |
| Word List - Learning Trial 2 | -1.42 | 1.19 | -3.4 | 0.7 |
| Word List - Learning Trial 3 | -1.19 | 0.90 | -2.8 | 0.8 |
| Word List - Recall | -1.77 | 1.27 | -3.3 | 2.0 |
| Word List - Intrusions | -1.43 | 1.09 | -2.6 | 0.8 |
| Word List - Savings (%) | -2.02 | 1.56 | -3.9 | 1.7 |
| Discriminability (%) | -1.53 | 1.60 | -3.9 | 1.1 |
| Figures - Copy | 0.06 | 1.05 | -2.0 | 1.5 |
| Figures - Delayed Recall | -1.34 | 1.51 | -3.4 | 1.7 |
| Figures - Savings (%) | -1.18 | 1.15 | -2.8 | 0.8 |
| Phonemic Fluency (%) | -0.39 | 1.31 | -3.4 | 1.5 |
| Trail Making Test A | 0.12 | 1.03 | -2.0 | 1.7 |
| Trail Making Test B | -0.50 | 1.24 | -2.7 | 1.4 |
| Trail Making Test B/A | -0.66 | 0.79 | -2.0 | 0.7 |

*Note. CSF = Cerebro spinal fluid; Aβ = amyloid beta; p-Tau = phospho-Tau; CERAD = Consortium to Establish a Registry for Alzheimer's Disease*

**Table S1. Clinical characteristics of the study sample.** Demographic, biomarker, and cognitive data for patients with Alzheimer's disease (AD).

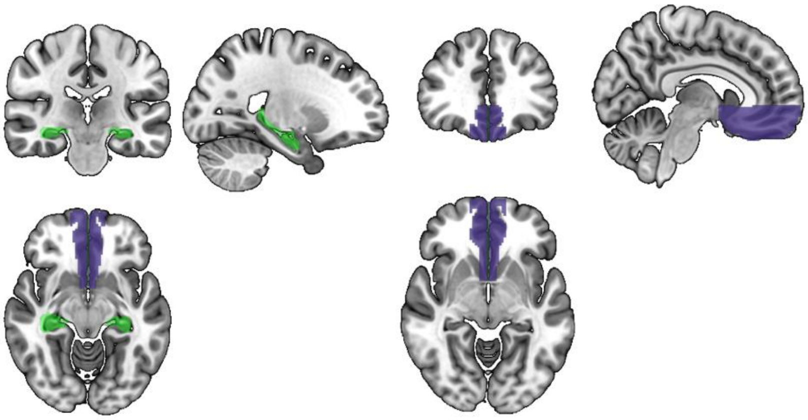

**Figure S1. Regions of interest used for small-volume correction analyses.** Bilateral hippocampal (green) and ventromedial prefrontal cortex (vmPFC; purple) masks were generated from the Harvard-Oxford Cortical and Subcortical Structural Atlases implemented in FSL and used for the hypothesis-driven analyses of autobiographical memory retrieval and memory-age-related activity.
